# Superworm gut–mouthpart microbiomes and community differentiation in polyethylene enrichments

**DOI:** 10.64898/2026.12.03.771070

**Authors:** Ifthikhar Zaman, Md. Anisuzzaman, Iftekhar Bin Naser, M. Mahboob Hossain, Mahdi Muhammad Moosa

## Abstract

Plastic-feeding insect larvae harbor microbial communities across distinct anatomical sites, while cultures derived from these insects provide an additional setting for examining bacterial communities associated with plastic surfaces and the surrounding medium. However, the extent and nature of compositional differences across these environments remain incompletely characterized. We profiled matched gut and mouthpart microbiomes of superworm (*Zophobas atratus*) larvae maintained under three feeding conditions and, independently, planktonic and linear low-density polyethylene (LLDPE)-associated communities from *ex vivo* enrichment cultures. The larval experiment yielded 36 microbiome profiles from 18 matched pools. Mouthpart communities exhibited higher effective Shannon diversity than paired gut communities in nearly all matched larval pools. Three genera, *Lactococcus*, *Enterococcus*, and *Pediococcus*, accounted for 62.9–88.6% of the shared gut–mouthpart relative-abundance mass across feeding conditions. In a separate experiment, six 37-day enrichment cultures derived from three matched larval source pools yielded 12 planktonic and LLDPE-associated endpoint profiles. All six cultures showed planktonic–LLDPE compositional differences (Bray–Curtis, 0.290–0.482), with greater directional agreement among gut-origin cultures, although generality remains uncertain with three source pools. Together, these findings show that a few dominant bacterial genera can account for much of the apparent similarity between gut and mouthpart microbiomes, while bacterial communities recovered from polyethylene surfaces can differ from those in the surrounding culture medium. These observations highlight the importance of sampling location and experimental context when studying insect-associated microbiomes.

**Impact Statement:** Superworms can consume synthetic plastics, raising questions about the organization and potential roles of their associated microbial communities. We compared bacteria from the mouthparts and guts of matched larval groups and found that much of their apparent microbiome similarity was attributable to a few abundant bacterial genera. In separate laboratory cultures containing linear low-density polyethylene (LLDPE), bacterial communities recovered from plastic surfaces differed from those in the surrounding liquid, although these differences varied among cultures. Our findings highlight the importance of anatomical location and cultivation conditions when interpreting microbial communities associated with plastic-feeding insects.

## Introduction

Plastic surfaces can provide habitats for microbial communities whose composition differs from that of the surrounding environment. Studies of the plastisphere have demonstrated that microbial colonization is influenced by environmental conditions and the availability of potential colonists, with surface-associated assemblages often differing from communities in the surrounding medium [1, 2]. Such differences highlight the importance of spatial context in microbial community organization, as distinct habitats can support different bacterial assemblages even within a shared environment. Plastic-feeding insects provide an additional setting in which to examine this ecological differentiation, because microorganisms associated with feeding materials encounter distinct anatomical environments within the host, while host-derived microbial communities can also be investigated under controlled *ex vivo* conditions.

Superworms (*Zophobas atratus*) have attracted considerable interest for their ability to consume synthetic polymers and the potential contribution of their gut microbiota to plastic processing [3, 4]. Previous studies have largely focused on the gut, examining microbial community composition under different plastic-feeding conditions and the involvement of gut-associated microorganisms in polymer transformation. The mouthparts, however, constitute the first site of physical interaction with ingested plastic. Through biting and chewing, they can mechanically fragment or abrade the material before it enters the digestive tract, potentially influencing the physical characteristics of the substrate subsequently encountered by gut microorganisms. Recent investigations have also considered the contributions of mouthparts and intestinal regions to plastic processing in superworms [5], highlighting the importance of processes occurring at different stages of ingestion.

Beyond their mechanical role, the mouthparts also represent a distinct microbial environment. Although mouthpart-associated microorganisms are exposed to feeding materials also encountered by the gut, the two anatomical compartments differ in their local conditions and interactions with the host. Studies in other insects have demonstrated that microbial communities can vary substantially across digestive compartments [6, 7]. In superworms, however, direct comparisons of mouthpart- and gut-associated bacterial communities, particularly from the same larvae, remain comparatively limited. An important question is therefore whether the two compartments harbor broadly similar bacterial assemblages or primarily share a small number of dominant taxa. Because highly abundant genera can disproportionately influence abundance-weighted community comparisons, apparent anatomical similarity may obscure differences among less abundant community members.

Insect-derived microbial communities can also be investigated outside the host through *ex vivo* cultivation. Previous work has established plastic-associated biofilm communities from superworm gut inocula following plastic exposure [8], while more recent studies have investigated microbial community dynamics during polyethylene enrichment of superworm-derived inocula [9]. These approaches enable the examination of microbial assemblages under conditions distinct from those within the larval digestive system. Within an enrichment culture, polymer-associated and planktonic fractions represent different microbial environments, potentially supporting assemblages with contrasting taxonomic compositions. Comparing these fractions within the same culture allows compositional differences to be examined while holding the inoculum and cultivation history in common. Extending this comparison to cultures derived from both gut and mouthpart material offers an opportunity to investigate whether fraction-associated differences recur across distinct anatomical sources. Thus, anatomical sampling within larvae and paired sampling of *ex vivo* culture fractions provide complementary perspectives on the spatial organization of microbial communities.

Here, we investigated bacterial community organization in *Z. atratus* using two independent experimental systems. First, we characterized matched gut and mouthpart microbiomes from larvae maintained under three feeding conditions: organic, organic plus plastic, and plastic only. We compared bacterial genus composition and diversity between the gut and mouthparts of *Z. atratus* larvae and examined patterns of microbial community similarity and differentiation between these anatomical sites. Second, we established separate gut- and mouthpart-derived enrichment cultures from the three matched larval source pools and compared their planktonic and linear low-density polyethylene (LLDPE)-associated bacterial communities after 37 days of cultivation. We evaluated the consistency and variability of within-culture compositional differences across source pools and anatomical origins. Together, these investigations characterize microbial community organization across anatomical compartments and *ex vivo* culture fractions in the context of plastic exposure.

## Results

### Mouthpart microbiomes exhibit higher genus diversity than paired gut microbiomes

Previous studies have demonstrated that bacterial communities can differ substantially across insect digestive compartments [6, 7]. Recent work in *Z. atratus* has also suggested different contributions of the mouthparts and hindgut to polypropylene microplastic processing, although the associated microbial communities were not directly compared [5]. Because mouthparts are the first structures to contact feeding substrates, we investigated whether their associated bacterial communities resemble those of the gut across three larval feeding conditions (Fig. 1A).

**Figure 1.**
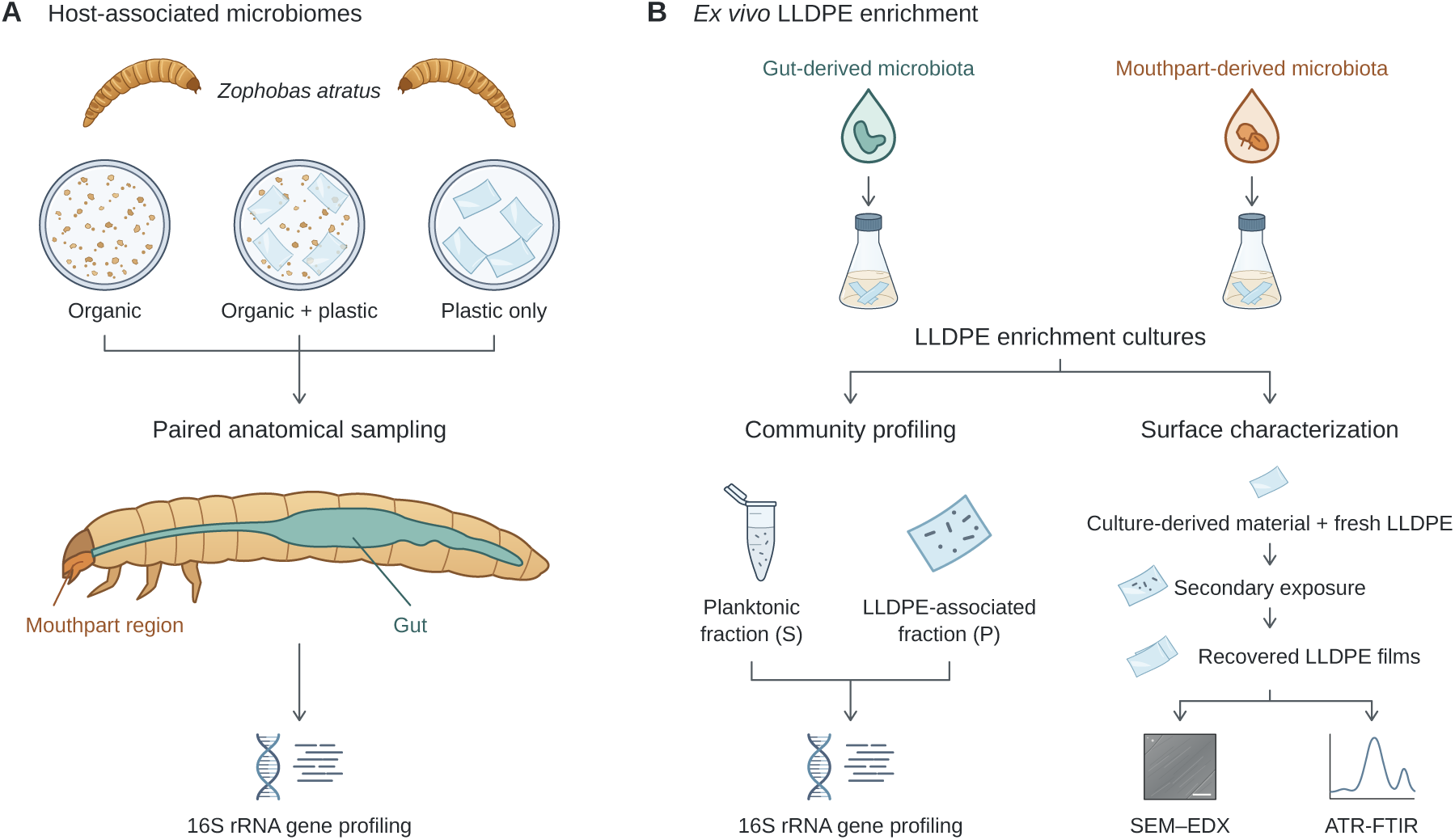
Experimental design for host-associated microbiome profiling and *ex vivo* LLDPE enrichment. **A,** Host-associated microbiomes of *Zophobas atratus* larvae maintained under three feeding conditions: organic, organic plus plastic, and plastic only. Paired gut and mouthpart-associated samples were collected for 16S rRNA gene profiling. **B,** *Ex vivo* LLDPE enrichment cultures established separately from gut- and mouthpart-derived microbiota. Planktonic (S) and LLDPE-associated (P) fractions were collected for community profiling. Material from the enrichment cultures was also used in secondary exposures of fresh LLDPE films. Recovered films were characterized by scanning electron microscopy coupled with energy-dispersive X-ray spectroscopy (SEM–EDX) and attenuated total reflectance Fourier-transform infrared spectroscopy (ATR-FTIR).

We compared genus-level bacterial composition and diversity between matched gut and mouthpart samples of *Z. atratus* larvae across three feeding conditions: organic (rice bran), organic plus plastic (rice bran + LLDPE), and plastic only (Fig. 2). Mouthpart communities exhibited higher effective Shannon diversity than their paired gut communities in 17 of 18 pools, including all six pairs in the organic and organic-plus-plastic conditions and five of six pairs in the plastic-only condition (Fig. 2B; Table S3). The mean effective number of genera was 8.73 in mouthparts compared with 5.23 in the gut under the organic condition, 9.46 versus 5.31 under organic plus plastic, and 5.06 versus 4.17 under the plastic-only condition.

**Figure 2.**
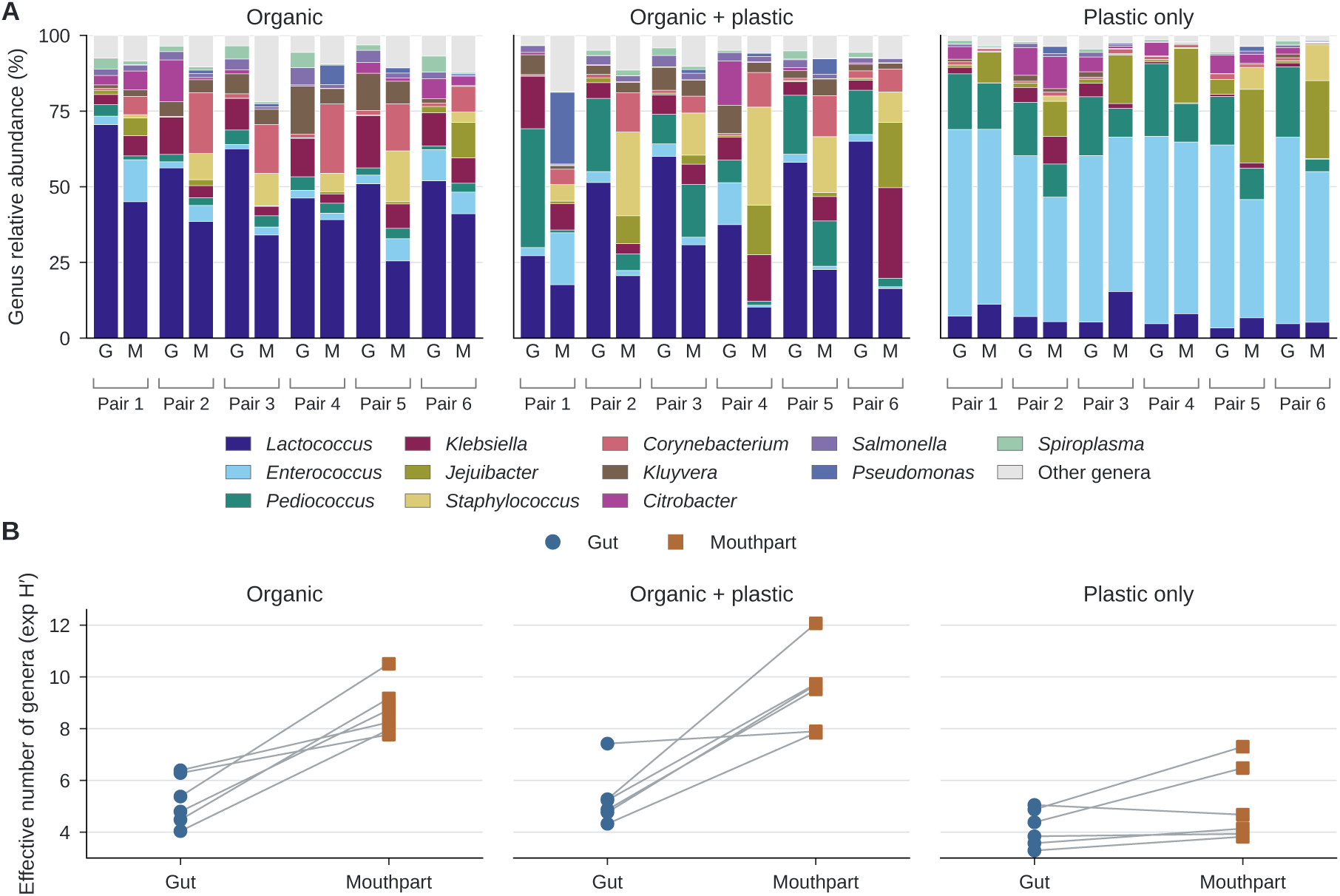
Mouthpart and gut microbiomes share dominant genera despite differences in community diversity. **A,** Genus-level relative abundances of gut (G) and mouthpart (M) bacterial communities from *Z. atratus* larvae under three feeding conditions: organic, organic plus plastic, and plastic only. Each bracket identifies a matched gut–mouthpart pair derived from the same pool of ten larvae. Six matched pairs were sampled per feeding condition, with one rearing container per condition. The most abundant genera are shown individually, while the remaining genera are grouped as Other genera. **B,** Effective Shannon diversity, expressed as the effective number of genera [exp(*H^′^*), where *H^′^* is Shannon entropy]. Each line connects the gut and mouthpart measurements from a matched pool. Comparisons among feeding conditions are descriptive.

Despite these diversity differences, the same genus had the highest mean relative abundance in both anatomical compartments within each feeding condition (Fig. 2A; Table S2). *Lactococcus* predominated in the organic condition, accounting for a mean relative abundance of 56.4% in gut communities and 37.2% in mouthpart communities. It also predominated in the organic-plus-plastic condition, representing 49.9% and 19.7% of the respective communities. In contrast, *Enterococcus* was the most abundant genus in both compartments under the plastic-only condition, representing 59.0% of gut and 49.3% of mouthpart communities. Thus, mouthpart and gut communities shared their dominant genus within each feeding condition, but differed in overall genus-level diversity and relative-abundance structure.

### Three abundant genera account for most gut–mouthpart compositional overlap

Although gut and mouthpart communities differed in genus-level diversity, they shared several abundant genera (Fig. 2). To quantify their compositional similarity, we calculated Bray–Curtis dissimilarity between the paired gut and mouthpart profiles (Fig. 3A). Mean dissimilarity was 0.408 in the organic condition, 0.583 in the organic-plus-plastic condition, and 0.269 in the plastic-only condition, indicating that the extent of anatomical overlap varied among the three feeding conditions. We next examined whether these patterns were disproportionately influenced by three abundant genera, *Lactococcus*, *Enterococcus*, and *Pediococcus* (Fig. 2A). After computationally excluding these genera and renormalizing the remaining relative abundances, Bray–Curtis dissimilarity increased in 16 of 18 matched pairs (Fig. 3B; Table S3). The mean recalculated dissimilarities were 0.632, 0.651, and 0.655, respectively, indicating that the remaining community profiles were generally more dissimilar and that mean dissimilarities converged across the three conditions.

**Figure 3.**
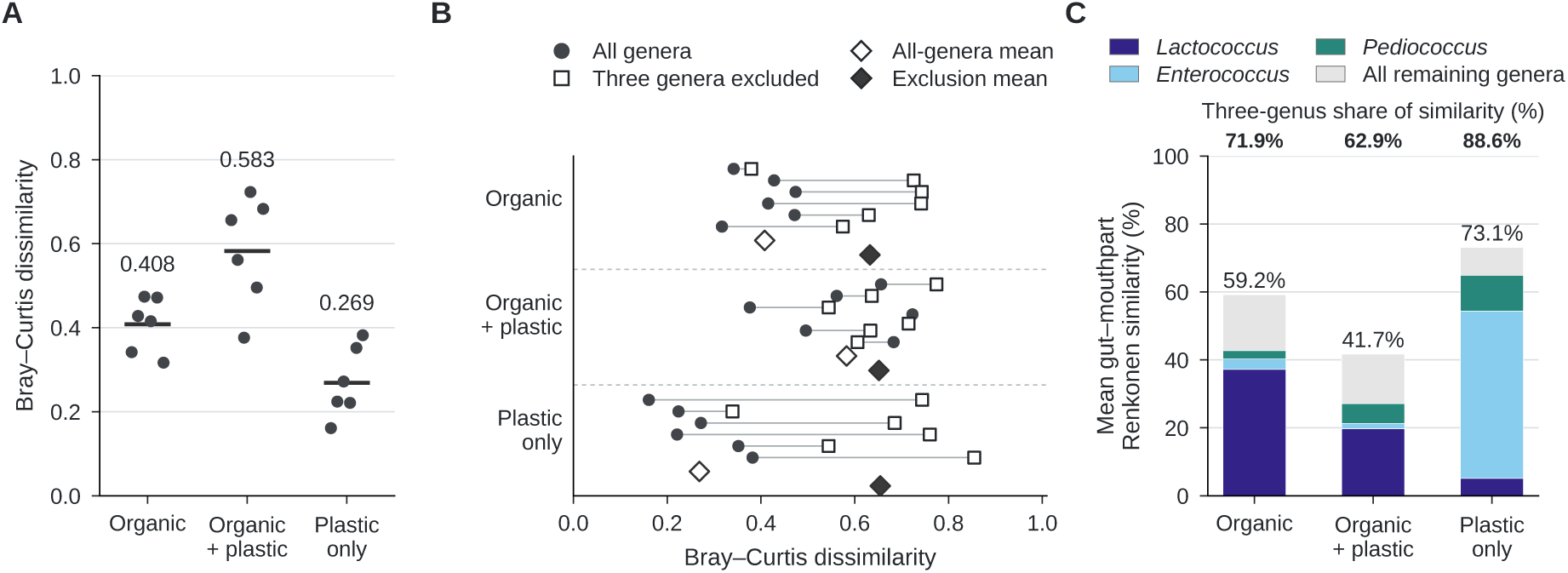
Three abundant genera account for most gut–mouthpart compositional similarity. **A,** Bray–Curtis dissimilarity between paired gut and mouthpart genus-level profiles across the three feeding conditions. Horizontal ticks and accompanying values indicate arithmetic means across the six matched pairs within each condition. **B,** Sensitivity analysis showing Bray–Curtis dissimilarity before (filled circles) and after (open squares) computational exclusion of *Lactococcus*, *Enterococcus*, and *Pediococcus*, followed by renormalization of the remaining relative abundances. Lines connect the two measurements for each matched pair. Open and filled diamonds indicate the respective condition means. Near-overlapping symbols for one pair are slightly staggered vertically for visibility without changing their horizontal positions. **C,** Genus-specific contributions to Renkonen similarity between matched gut and mouthpart communities. Renkonen similarity represents compositional overlap, calculated by summing the smaller relative abundance of each genus across the two profiles, and is equivalent to one minus Bray–Curtis dissimilarity for normalized profiles. Stacked bars show the mean contributions of *Lactococcus*, *Enterococcus*, *Pediococcus*, and all remaining genera. Values above the bars indicate mean total Renkonen similarity. The three-genus share of similarity was calculated separately for each matched pair and then averaged across pairs within each feeding condition; therefore, these percentages are not ratios of the displayed mean contributions. Each feeding condition was represented by one rearing container, with six matched pools sampled within it.

To identify which genera contributed most to the observed similarity, we used the Renkonen similarity index, an ecological measure of compositional overlap that reflects the relative abundances shared between two communities [10, 11]. The index also allows us to quantify how much individual genera contribute to the overall similarity (Fig. 3C). Mean gut–mouthpart Renkonen similarity was 59.2% in the organic condition, 41.7% in the organic-plus-plastic condition, and 73.1% in the plastic-only condition. *Lactococcus* contributed the largest component of similarity in the organic and organic-plus-plastic conditions, accounting for 37.2 and 19.7 percentage points, respectively. In the plastic-only condition, *Enterococcus* contributed 49.3 percentage points, followed by *Pediococcus* at 10.5 percentage points. Together, the three genera accounted for an average of 71.9%, 62.9%, and 88.6% of Renkonen similarity between matched gut–mouthpart pairs in the organic, organic-plus-plastic, and plastic-only conditions, respectively. Thus, much of the compositional similarity between gut and mouthpart microbiomes was concentrated in a small number of abundant genera, while the remaining community profiles generally showed greater dissimilarity after their exclusion and renormalization.

### Planktonic and LLDPE-associated communities exhibit a recurrent compositional contrast

Plastic surfaces can support bacterial assemblages that differ from communities in the surrounding environment [2]. Previous work has also demonstrated that plastic-associated microbial communities can be established from superworm gut microbiota through *ex vivo* enrichment [8]. We therefore investigated whether bacterial communities recovered from LLDPE films differed from those in the surrounding liquid in independently established enrichment cultures. Six cultures were established from three matched larval source pools, each comprising three larvae. Gut-origin cultures 1–3 and mouthpart-origin cultures A–C were derived from the same pools (1/A, 2/B, and 3/C, respectively) and incubated separately with LLDPE for 37 days. At the endpoint, we characterized the planktonic (S) and LLDPE-associated (P) fractions from each culture (Fig. 4A). Community composition varied considerably across cultures, but distinct relative-abundance profiles were observed between the two fractions within each culture.

**Figure 4.**
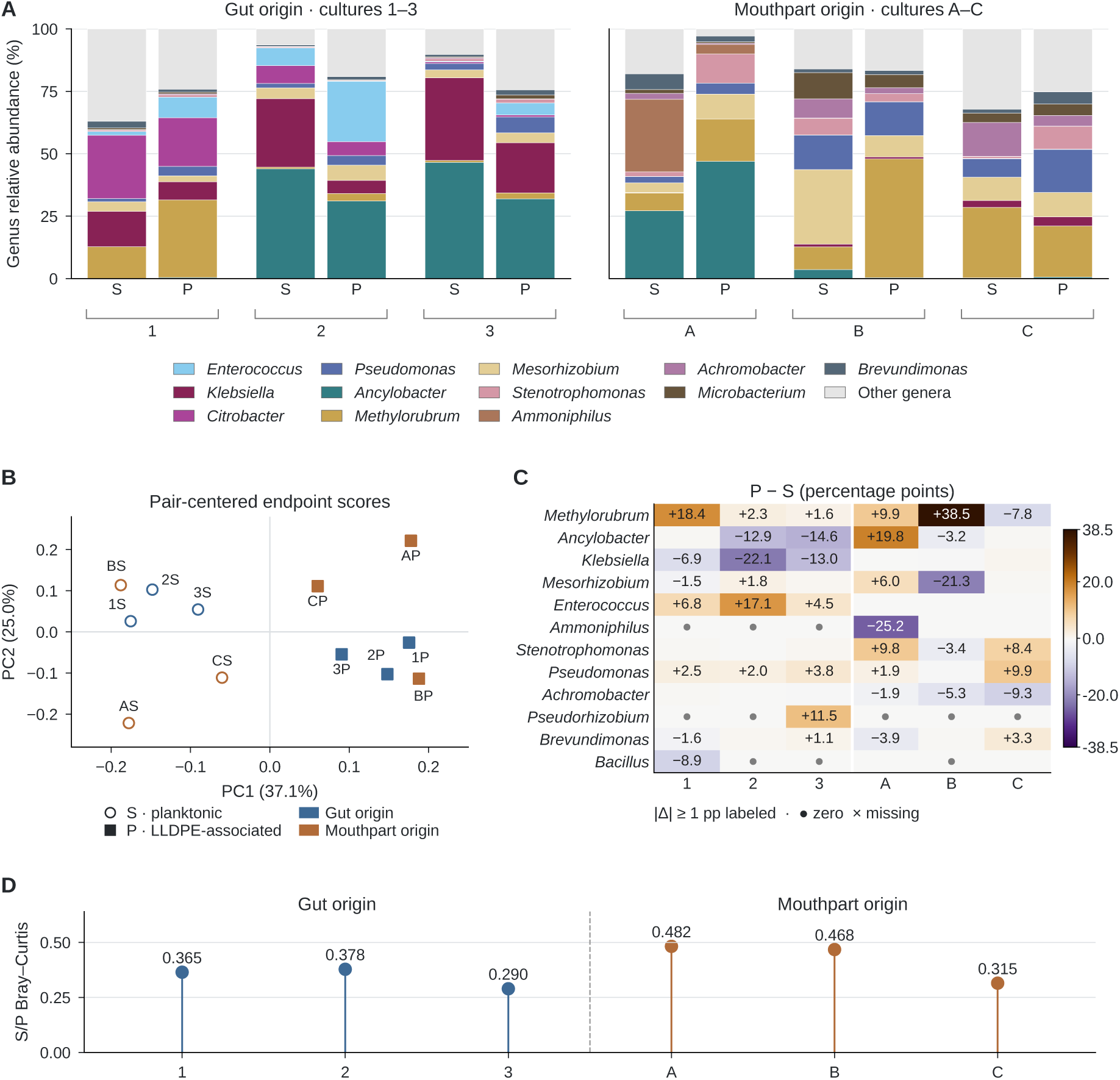
LLDPE-associated and planktonic communities exhibit recurrent compositional differences despite taxonomic variation. Six *ex vivo* enrichment cultures were established from three matched pools of *Z. atratus* larvae previously fed LLDPE, with three larvae per pool. Gut-origin cultures 1–3 and mouthpart-origin cultures A–C were derived from the same larval pools (1/A, 2/B, and 3/C, respectively) and grown separately for 37 days in minimal salts medium with linear low-density polyethylene (LLDPE) as the only intentionally supplied carbon source. Each culture yielded paired planktonic (S) and LLDPE-associated (P) community profiles at the endpoint. **A,** Genus-level relative abundances of the endpoint communities, with brackets identifying the paired S and P fractions within each culture. **B,** Principal component analysis (PCA) of Hellinger-transformed genus-level profiles after centering each S/P pair around its midpoint. Open circles represent planktonic communities and filled squares represent LLDPE-associated communities; blue and orange indicate gut-origin and mouthpart-origin cultures, respectively. Axis percentages indicate explained variation in the pair-centered profiles. **C,** Differences in genus-level relative abundance between LLDPE-associated and planktonic communities (P minus S), expressed in percentage points. Values with absolute differences of at least one percentage point are labeled. Dots indicate exact zeros, crosses indicate missing values, and unmarked cells represent smaller nonzero differences. **D,** Bray–Curtis dissimilarity between paired S and P communities within each culture.

To quantify compositional differences between the planktonic (S) and LLDPE-associated (P) communities, we calculated Bray–Curtis dissimilarity between the paired fractions within each culture. Dissimilarities ranged from 0.290 to 0.482 across the six cultures, with values of 0.365, 0.378, and 0.290 in gut-origin cultures 1–3 and 0.482, 0.468, and 0.315 in mouthpart-origin cultures A–C, respectively (Fig. 4D; Table S5). We then used principal component analysis (PCA) of Hellinger-transformed relative abundances, after centering each S/P pair around its midpoint, to examine whether the compositional contrasts shared a common direction across cultures. The first two principal components explained 37.1% and 25.0% of the variation in the centered profiles, respectively (Fig. 4B). The pair-centered ordination showed a broadly shared direction of within-culture S/P compositional differences along PC1, despite variation in their magnitude and taxonomic composition.

To assess whether the compositional contrasts shared a directional component, we performed an exploratory exact sign-flip analysis that preserved the matching of gut- and mouthpart-origin cultures within the three larval source pools. The test yielded *p* = 0.25, the smallest attainable value with three independent source pools and a sign-invariant test statistic (Table S6). Consequently, conventional statistical significance was unattainable at this level of replication. The source-pool-averaged compositional shifts nevertheless showed partial directional agreement (pairwise cosine similarities, 0.285–0.377), including after the exclusion of selected abundant genera. These findings suggest a shared component of the S/P compositional contrasts, but its generality cannot be established from three source pools. Moreover, the endpoint comparisons do not establish whether the observed differences arose through selective attachment, differential growth, or other processes during incubation.

### Genus-level differences between planktonic and LLDPE-associated communities vary among cultures

To identify the genera contributing to the compositional differences between planktonic (S) and LLDPE-associated (P) communities, we calculated the difference in genus-level relative abundance between the paired fractions of each culture (Fig. 4C; Table S4). Several genera exhibited recurring directional differences, although their magnitudes varied considerably among cultures. *Methylorubrum* was more abundant in the LLDPE-associated fraction in five of the six cultures, with P-minus-S differences ranging from +1.6 to +38.5 percentage points. The largest increase occurred in mouthpart-origin culture B (+38.5 percentage points), whereas culture C showed the opposite pattern, with a decrease of 7.8 percentage points. *Ancylobacter* exhibited greater variability, showing lower relative abundance in the LLDPE-associated fractions of gut-origin cultures 2 and 3 (-12.9 and -14.6 percentage points, respectively), but higher relative abundance in mouthpart-origin culture A (+19.8 percentage points).

Some genus-level patterns were more consistent among cultures established from the same anatomical source. In all three gut-origin cultures, *Enterococcus* was more abundant in the LLDPE-associated fraction, with increases of 6.8, 17.1, and 4.5 percentage points in cultures 1–3, respectively. Conversely, *Klebsiella* showed lower relative abundance in the associated fraction of all three cultures, with differences of -6.9, -22.1, and -13.0 percentage points. Mouthpart-origin cultures exhibited larger overall S/P compositional shifts than their matched gut-origin counterparts in all three larval source pools, although their shifts were less directionally consistent across pools. The matched-pool test comparing gut- and mouthpart-origin compositional shifts also yielded *p* = 0.25, the smallest attainable value with three independent source pools (Table S6). Overall, the LLDPE-associated communities exhibited both recurring genus-level differences relative to their paired planktonic communities and substantial variation in these differences among individual cultures.

### Recovered LLDPE films exhibit heterogeneous surface and chemical characteristics

To characterize LLDPE films recovered after secondary 14-day exposures using material from the enrichment cultures, we performed scanning electron microscopy (SEM), energy-dispersive X-ray spectroscopy (EDX), and attenuated total reflectance Fourier-transform infrared (ATR-FTIR) spectroscopy on six films (S01–S06). These included direct gut- and mouthpart-culture treatments and clarified culture-supernatant treatments, with or without heat treatment. SEM revealed heterogeneous surface appearances among the examined films (Fig. S1). The selected field from S01 displayed numerous irregular aggregates, whereas S04 exhibited a comparatively smooth surface with striations. Other fields showed variable distributions of aggregates and surface features.

EDX analysis of 14 technical spots across the six films revealed substantial variation in elemental composition (Fig. S2; Table S7). The two analyzed spots on S01 exhibited atomic oxygen-to-carbon (O/C) ratios of 0.315 and 0.819, whereas ratios at the remaining spots ranged from 0 to 0.062. ATR-FTIR spectra exhibited characteristic polyethylene-associated methylene C–H stretching features in the 3000–2800 cm*^−^*^1^ region [12], with differences in spectral profiles among the recovered films (Fig. S3; Table S8). Additional variation was observed in the O–H-associated and fingerprint regions. Together, these analyses documented heterogeneous surface morphology, elemental composition, and infrared spectral features among the recovered LLDPE films.

## Discussion

### Shared dominant genera coexist with anatomical differentiation of larval microbiomes

The consistently higher effective Shannon diversity of mouthpart microbiomes (Fig. 2B) suggests that the two anatomical compartments provide different contexts for bacterial community assembly. Mouthparts are directly exposed to feeding substrates and the surrounding environment, potentially encountering a broader range of microorganisms, whereas conditions within the gut may favor the persistence or proliferation of a narrower subset. Differences in microbial composition among digestive compartments have been documented in mosquitoes, and anatomical filtering has been demonstrated experimentally in turtle ants [6, 7]. These studies provide ecological precedents for compartment-specific community organization, although the mechanisms involved may differ among insects. In our system, the observed diversity contrast is consistent with differential environmental exposure or selection, but the relative contributions of these processes remain unresolved.

An interesting feature of our results is that greater mouthpart diversity did not necessarily coincide with different dominant genera. Within each feeding condition, the same genus predominated in both compartments (Fig. 2A), suggesting a shared component of the bacterial community despite differences in their relative-abundance distributions. The Renkonen similarity analysis revealed that much of this compositional overlap was concentrated in three genera, *Lactococcus*, *Enterococcus*, and *Pediococcus* (Fig. 3C). Their computational exclusion increased gut–mouthpart Bray–Curtis dissimilarity in most matched pairs (Fig. 3B), revealing greater differences among the remaining genera. Because the analysis involves exclusion and renormalization of relative abundances, it should be interpreted as a sensitivity analysis of community composition rather than evidence that these genera biologically suppress or obscure other bacteria. Nevertheless, the findings illustrate how shared dominance by a small number of taxa can produce substantial overall similarity between communities that differ in diversity and in the relative representation of other genera.

Despite their differences in diversity and broader community composition, mouthpart and gut microbiomes shared dominant bacterial genera, with much of their compositional overlap attributable to *Lactococcus*, *Enterococcus*, and *Pediococcus* (Figs. 2 and 3C). A similar pattern has been observed in honeybees, where mouthpart and midgut communities shared numerous bacterial taxa despite having distinct overall compositions [13]. These findings suggest that anatomical differentiation does not necessarily preclude substantial microbial overlap. In our larvae, shared exposure to feeding-associated microorganisms or exchange between anatomical compartments could contribute to this overlap, while local ecological conditions may influence the relative abundances of individual genera. The direction and mechanisms of microbial exchange, however, remain to be established.

The observed anatomical correspondence was also evident across feeding conditions, with mouthpart and gut communities exhibiting parallel patterns of bacterial dominance. *Lactococcus* predominated in both compartments under organic and organic-plus-plastic feeding, whereas *Enterococcus* dominated under plastic-only feeding (Fig. 2A). A comparable association between diet and microbiota across anatomical compartments has been reported in honeybees, where experimentally altered diet quality was associated with changes in both gut and mouthpart bacterial communities [14]. Together, these observations suggest that feeding-associated influences may shape bacterial communities across multiple anatomical compartments, even as those communities retain distinct diversity and compositional profiles (Figs. 2 and 3).

### Ecological differentiation at the LLDPE interface occurs without a uniform taxonomic signature

Beyond anatomical compartmentalization within the host, microbial communities can also differentiate between physical habitats within the same environment. Plastic surfaces provide opportunities for microbial attachment and biofilm development, and previous studies have demonstrated compositional differences between plastic-associated and surrounding planktonic communities [2, 15]. To investigate this phenomenon in *Z. atratus*-derived microbiota, we established *ex vivo* enrichment cultures using microbial communities from larval gut and mouthpart samples in minimal salts medium with LLDPE as the only intentionally supplied carbon source. Within each culture, we compared the planktonic community in the surrounding liquid with the community recovered from the LLDPE surface. These two fractions exhibited distinct genus-level compositions across all six independently established cultures (Fig. 4A,D). Despite considerable variation in community composition among cultures, pair-centered ordination revealed a recurring compositional contrast between the two fractions (Fig. 4B). These observations suggest that surface-associated and planktonic communities can differentiate under the same enrichment conditions, even when originating from a common microbial inoculum.

Previous work has established that superworm gut microbiota can give rise to plastic-associated microbial communities under *ex vivo* conditions. Liu et al. developed reproducible biofilm communities from the gut microbiota of plastic-fed *Z. atratus* larvae through enrichment involving high-density polyethylene, polypropylene, and polystyrene [8]. Our observations extend this ecological perspective to LLDPE enrichment cultures established from both gut and mouthpart inocula, with direct comparisons between polymer-associated and planktonic communities. Although the overall distinction between fractions was recurrent, the contributions of individual bacterial genera varied substantially among cultures (Fig. 4C). *Methylorubrum*, for example, exhibited higher relative abundance in the LLDPE-associated fraction in five of six cultures, whereas *Ancylobacter* showed differences in opposite directions among cultures. Such heterogeneity suggests that the observed community differentiation was not driven by uniform enrichment of a single bacterial genus.

Previously, we showed that two strains of *Pseudomonas aeruginosa* isolated from the frass of plastic-fed *Z. atratus* larvae exhibited plastic-degrading capabilities [16]. In the present study, *Pseudomonas* had low relative abundance in gut microbiomes but was more abundant in mouthpart microbiomes and was also detected in all *ex vivo* enrichment profiles (Table S2, Table S4). These findings highlight the distinction between culture-based isolation and community-level profiling, as well as the importance of sampling location. Nevertheless, differences between frass and dissected tissues, together with the limited functional resolution of 16S rRNA profiling, prevent us from determining whether the *Pseudomonas* detected here possess the same putative plastic-degradation pathways as the previously sequenced isolates.

The coexistence of recurring community-level differentiation and variable genus-level patterns raises questions about the ecological processes operating during enrichment. Surface attachment, biofilm-associated interactions, local physicochemical conditions, and the availability of microbial metabolites may all contribute to the distinct compositions of planktonic and LLDPE-associated communities.

### Microbial colonization in *ex vivo* LLDPE enrichments: implications for polymer utilization

The recovery of distinct LLDPE-associated microbial communities under nutrient-limited conditions raises an important question about the carbon sources sustaining these communities. In our *ex vivo* experiment, LLDPE was the only intentionally supplied carbon source in the minimal salts medium, creating conditions in which microorganisms capable of exploiting polymer-associated resources are likely to be favored. Nonetheless, microbial growth in polyethylene-containing media does not necessarily establish utilization of the polymer backbone. Residual nutrients and microbial biomass introduced with the inoculum, as well as potentially bioavailable compounds associated with the polymer, could provide alternative carbon sources. This distinction is particularly relevant in light of recent work demonstrating that bacterial communities enriched on a low-molecular-weight polyethylene preparation utilized associated alkanes and oxidized hydrocarbons without detectable degradation of the polymeric component [17]. Thus, microbial association with LLDPE and utilization of polyethylene-derived carbon represent related but distinct biological processes.

Our characterization of recovered LLDPE films provides complementary observations about the polymer-associated environment. SEM revealed heterogeneous surface features (Fig. S1), while EDX showed localized variation in elemental composition (Fig. S2). Elevated O/C ratios on S01 coincided with detectable calcium and phosphorus, while sodium and chlorine were detected on other films (Table S7). These patterns may reflect mineral deposition or residual salts rather than polyethylene oxidation. ATR-FTIR spectra retained characteristic polyethylene-associated absorption features but also exhibited variation among the recovered films (Fig. S3). These observations are compatible with the presence of heterogeneous surface-associated material, although the contribution of biological deposits, preparation residues, or chemical changes to the polymer itself remains unresolved. Furthermore, the absence of suitable pristine and abiotic-incubation comparators, together with unresolved FTIR reference measurements, limits the interpretation of these differences as evidence of polymer transformation. The characterized films came from secondary 14-day exposures derived from the enrichment cultures, rather than the sequenced endpoint fractions, precluding direct comparisons with the microbiome profiles.

Establishing polymer biodegradation requires distinguishing surface colonization, chemical modification, polymer-chain cleavage, and assimilation of polymer-derived carbon. Previous studies of plastic-fed superworms have examined polymer molecular-weight distributions to investigate depolymerization [3], whereas stable-isotope approaches can trace polyethylene-derived carbon into microbial metabolic products [18]. Our findings primarily address a complementary ecological question: how superworm-derived microbial communities become differentiated between polymer-associated and planktonic environments under carbon-limited enrichment conditions.

### Ecological implications and experimental boundaries of superworm microbiome differentiation

Several aspects of the experimental design define the scope of our findings. Each larval feeding condition was represented by a single rearing container, limiting our ability to distinguish dietary influences from container-specific effects. The six *ex vivo* enrichment cultures were grown separately but originated from only three matched larval source pools, limiting independent replication and the statistical resolution of comparisons between planktonic and LLDPE-associated communities. Furthermore, microbial communities were characterized only at the 37-day endpoint, preventing direct assessment of community succession during enrichment. The *in vivo* and *ex vivo* experiments were also conducted independently, and the marked differences in their community compositions (Fig. S4) should not be interpreted as evidence of a longitudinal transition from host-associated to enriched communities.

Taken together, our findings highlight the ecological complexity of superworm-associated microbial communities. Within larvae, shared bacterial dominance can coexist with anatomical differentiation, while under *ex vivo* enrichment conditions, polymer-associated and planktonic communities exhibit recurrent compositional contrasts despite variation in their taxonomic composition. More broadly, these findings underscore the importance of systematically exploring how microbial communities assemble, differentiate, and potentially adapt to distinct ecological niches.

## Materials and methods

### Larval rearing and paired anatomical sampling

Larvae of *Z. atratus*, approximately two months old at acquisition, were obtained from Greenfield Agro (Mirpur, Dhaka, Bangladesh), where they had been reared on wheat bran. Species identification was based on phenotypic characteristics. Larvae were maintained at temperatures not exceeding 30 °C.

The feeding experiment comprised three conditions: organic feed (rice bran; A, control), organic feed supplemented with linear low-density polyethylene (LLDPE; B), and LLDPE alone (C), with one rearing container per condition. LLDPE film was obtained from a local vendor as manufacturer-labelled LLDPE, and polymer identity was assessed by FTIR before use. The film was cut into 10 cm *×* 10 cm squares, washed with 70% ethanol, rinsed three times with sterile distilled water, and dried before introduction into the rearing containers.

During an initial 15-day acclimation period, larvae in conditions A and C received rice bran, whereas those in condition B received rice bran together with LLDPE. Subsequently, fresh rice bran was supplied to condition A and fresh rice bran together with LLDPE to condition B. For condition C, rice bran was withdrawn and larvae received LLDPE alone for 15 days, followed by a further 36 days of feeding after replacement with fresh LLDPE. Frass was removed daily from condition C. All three conditions were initiated and terminated concurrently. Feed quantities, LLDPE mass, and film thickness were not recorded.

Before dissection, larvae were chilled at 4 °C for 2 h. Dissections were performed in a laminar-flow hood using autoclaved instruments that were cleaned with 70% ethanol and flame-sterilized between procedures. Larvae were not surface-sterilized before dissection. Mouthpart samples were collected by excising the anterior half of the head with scissors, primarily encompassing the mandibles and adjacent structures. Some additional head tissue or cuticle may have been included in these samples.

For each feeding condition, six pools of ten larvae were sampled. Gut and mouthpart material from each pool constituted a matched anatomical pair. Samples were collected into sterile Falcon tubes and stored at *−*80 °C until further processing. In total, 18 matched pools yielded 36 sequencing libraries (Table S1).

### *Ex vivo* cultures and fraction collection

Six *ex vivo* enrichment cultures were established independently of the host-associated feeding experiment using three matched source pools of *Z. atratus* larvae, with three larvae per pool. Before culture establishment, the donor larvae had been exposed to LLDPE for 30 days, comprising an initial 15-day period with LLDPE followed by 15 days of feeding with fresh LLDPE. Gut and mouthpart material from each larval pool was used to establish separate cultures, designated 1–3 (gut) and A–C (mouthpart), with corresponding pairs 1/A, 2/B, and 3/C originating from the same source pools.

Gut and mouthpart material was homogenized separately in mineral salts broth (MSB) by vortexing at high speed for 30 min. For each culture, 1 mL of homogenate was inoculated into 200 mL of MSB (pH 7), prepared as described previously [19]. Each culture received three LLDPE film squares (4 cm *×* 4 cm), prepared by washing with 70% ethanol, rinsing three times with sterile distilled water, and drying. No additional polymer pretreatment was applied. Cultures were incubated without shaking at 37 °C for 37 days.

At the endpoint, two fractions were collected from each culture: the planktonic fraction (S) and the LLDPE-associated fraction (P). To recover LLDPE-associated biomass, the films were transferred to sterile Falcon tubes containing 20 mL of 10*×* phosphate-buffered saline (PBS), and attached material was detached using sterile glass beads. The resulting suspension was centrifuged at 15,000 rpm for 15 min. Planktonic biomass was recovered by centrifuging the remaining culture medium, after removal of the films, under the same conditions. The resulting cell pellets were stored at *−*80 °C until DNA extraction.

An inoculated control culture containing MSB without LLDPE was maintained alongside the enrichment cultures under otherwise identical incubation conditions. No growth was detected in the control by colony-forming unit (CFU) enumeration at day 20 or at the final endpoint. No time-zero community profiles were available. Material from the enrichment cultures was also used to establish secondary LLDPE film-exposure treatments for surface characterization, as described below.

### Amplicon sequencing and taxonomy

Genomic DNA extraction, 16S rRNA gene amplification, library preparation, and Oxford Nanopore sequencing were performed commercially by DNA Solution Ltd. (Dhaka, Bangladesh). Genomic DNA was extracted using the DNeasy PowerSoil Pro Kit (QIAGEN), with DNA quality and concentration assessed by spectrophotometry and agarose gel electrophoresis. Near-full-length 16S rRNA gene amplicons, spanning the V1–V9 regions, were generated using primers 27F and 1492R. Libraries were prepared using the Native Barcoding Kit 96 (SQK-NBD114.96) and sequenced on an Oxford Nanopore MinION Mk1C with R10.4.1 flow cells. Basecalled sequencing reads were provided by the service provider for subsequent bioinformatic analysis.

Basecalled sequencing reads were inspected using SeqKit [20] and processed to retain near-full-length 16S rRNA gene sequences. Taxonomic profiling was performed using Emu [21], with minimap2 [22] for sequence alignment. The documented workflow used a read-length window of 1,400–1,700 bp, SeqKit v2.3.0, Emu v3.6.2, and minimap2 v2.30-r1287 with the map-ont alignment setting. Taxonomic assignments were obtained using a locally maintained Emu 2026 reference database [23]. Positive and negative sequencing controls were included in the sequencing workflow and excluded from downstream community analyses.

### Community composition and paired anatomical analyses

For community composition and diversity analyses, taxonomic abundance estimates obtained using Emu were aggregated at the genus level and normalized within each library to sum to one. Blank genus labels were assigned to an unclassified category. Table entries of zero indicate that no assignment was recorded for that genus in the corresponding profile. Composition panels display selected genera individually, with the remaining genera grouped for visualization. Full genus-level relative abundances are provided in Table S2 and Table S4.

For each library, effective Shannon diversity was calculated as exp(*−* ∑*_i_ p_i_* ln *p_i_*) using positive genus relative abundances *p_i_* [24]. Bray–Curtis dissimilarity between two profiles *p* and *q* was calculated as ∑*_i_|p_i_ − q_i_|/*∑*_i_* (*p_i_* + *q_i_*) [25]. Gut–mouthpart comparisons were performed on matched pools, with arithmetic means calculated across the six pairs within each feeding condition. Comparisons among feeding conditions were descriptive. As a sensitivity analysis, the three most abundant genera were excluded, the remaining relative abundances were renormalized within each profile, and Bray–Curtis dissimilarity was recalculated.

Compositional overlap between paired gut and mouthpart communities was quantified using the Renkonen similarity index, *S_R_* = ∑*_i_* min(*p_i_, q_i_*), where *p_i_* and *q_i_* represent the relative abundances of genus *i* in the two communities [10, 11]. For normalized profiles, the index ranges from zero to one and is equivalent to 1 *− D*_BC_, where *D*_BC_ is Bray–Curtis dissimilarity. Individual genus contributions were calculated as min(*p_i_, q_i_*). The combined contribution of the three abundant genera selected for the sensitivity analysis was expressed as a percentage of total Renkonen similarity within each matched pair. These percentages were then averaged within each feeding condition, while mean genus-specific contributions and total similarity were calculated separately across matched pairs.

### *Ex vivo* endpoint contrasts and comparison across experiments

Differences between paired LLDPE-associated (P) and planktonic (S) communities were quantified using genus-level relative-abundance differences (P minus S, expressed in percentage points) and Bray–Curtis dissimilarity. To examine community-level differentiation while accounting for between-culture variation, principal component analysis (PCA) was performed on Hellinger-transformed (square-root-transformed) relative-abundance profiles after centering each S/P pair around its midpoint [26]. PCA was computed using singular value decomposition, with explained-variance percentages calculated from the pair-centered data.

Exploratory differences between paired LLDPE-associated and planktonic communities were assessed using exact sign-flip permutation tests on Hellinger-transformed abundance differences (Table S6). Because the six cultures originated from three matched larval source pools, sign flips were applied jointly to the gut- and mouthpart-origin cultures within each pool. The test statistic was the Euclidean norm of the mean paired difference vector, scaled by 1/√2. Differences between gut- and mouthpart-origin S/P contrasts were evaluated by exchanging anatomical-origin labels within each matched source pool. Both tests enumerated all eight possible sign configurations across the three pools. Directional agreement among source pools was further assessed using pairwise cosine similarities between their mean S/P difference vectors. Sensitivity analyses repeated the matched-pool tests after excluding selected genera and renormalizing the remaining abundances. Robustness was additionally assessed by omitting both cultures from each source pool in turn and examining the remaining compositional contrasts. Comparisons between the independent host-associated and *ex vivo* experiments were descriptive, with selected genera visualized using a common log_10_(1 + relative abundance in percent) color scale (Fig. S4).

### Recovered film characterization

Six LLDPE films (S01–S06) were recovered from secondary exposure experiments established using material from the 37-day *ex vivo* enrichment cultures described above. Culture material was collected from the original mineral salts broth (MSB) enrichments and used to establish six treatments with fresh LLDPE films prepared as described previously. For the direct-culture treatments, fresh LLDPE was introduced into mouthpart-derived (S01) or gut-derived (S02) culture material. For the remaining treatments, culture material was clarified by centrifugation at 15,000 rpm for 20 min, and the resulting supernatant was collected after removal of the cell pellet. Clarified mouthpart-derived supernatant was used without heat treatment (S03) or following heat treatment (S04), while clarified gut-derived supernatant was similarly used without (S05) or with (S06) heat treatment. Heat treatment was performed at 100 °C for 10 min. Fresh LLDPE films were introduced into each treatment and incubated for a further 14 days before recovery. These secondary exposures were derived from the original enrichment cultures but were distinct from the endpoint fractions collected for microbiome sequencing. Each recovered film was divided into separate pieces for scanning electron microscopy coupled with energy-dispersive X-ray spectroscopy (SEM–EDX) and attenuated total reflectance Fourier-transform infrared spectroscopy (ATR-FTIR).

For SEM–EDX, film preparation followed a previously described protocol [19] and included washing with 10*×* phosphate-buffered saline (PBS), fixation in 2.5% glutaraldehyde at 4 °C for 2–4 h, dehydration through a graded ethanol series, drying in a desiccator, and platinum coating. Surface imaging was performed on a JEOL JSM-7610F field-emission scanning electron microscope (JEOL Ltd., Tokyo, Japan). Images were acquired using a secondary-electron detector at an accelerating voltage of 15 kV, working distances of 7.4–8.0 mm, and magnifications ranging from *×*100 to *×*15,000. Displayed fields were selected based on viewing angle and their suitability for comparison with the corresponding EDX observations, with original instrument scale bars retained. Native micrographs (1,280 *×* 960 pixels) and instrument metadata were available for S01 (eight fields) and S02 (ten fields), while instrument-generated report images were available for S03–S06. Additional SEM images and metadata were provided for archival review.

Energy-dispersive X-ray spectra were acquired using a JEOL JED-2300 spectrometer at an accelerating voltage of 15.0 kV, probe current of 1.00 nA, and live acquisition time of 50 s. Elemental composition was quantified using standardless ZAF correction. Fourteen spot spectra were recorded across the six films: two each for S01 and S02, one for S03, four for S04, two for S05, and three for S06, at magnifications ranging from *×*1,000 to *×*10,000. Elemental atomic percentages were obtained from the instrument-generated reports. For each spot, the atomic oxygen-to-carbon ratio (O/C) was calculated by dividing the oxygen atomic percentage by the carbon atomic percentage. Film-level values represent arithmetic means of technical spots, except for S03, which was represented by a single measurement. Available EDX records included spectral graphs and elemental-composition tables, but the precise locations of the measurement spots were not documented.

For ATR-FTIR analysis, film pieces were washed with 10*×* PBS and dried in a desiccator. Unlike the SEM–EDX preparation, the ATR-FTIR samples did not undergo glutaraldehyde fixation or graded ethanol dehydration, and no final deionized-water rinse was recorded. Spectra were acquired using a Nicolet iS5 FT-IR spectrometer (Thermo Fisher Scientific, Madison, WI, USA) equipped with an iD7 single-reflection diamond ATR accessory. Spectral data were exported as wavenumber–transmittance (%T) pairs over approximately 400–4000 cm*^−^*^1^, with a data-point spacing of 0.482 cm*^−^*^1^ and 7,468 points per spectrum. Four separately supplied spectra identified as unexposed LLDPE controls were available on the same wavenumber grid; however, these were not documented as matched reference measurements acquired during the S01–S06 experimental session. Instrument-library searches identified poly(ethylene) as the highest-ranked match for these control spectra, with scores ranging from 61.6 to 64.6. Export files I-01 through I-06 corresponded to films S01 through S06, respectively. The number of co-added scans, nominal spectral resolution, background acquisition procedures, and application of ATR correction could not be established from the available records. Some exported transmittance values exceeded 100%, and the origin of these values could not be determined. Native instrument-reported transmittance was therefore plotted without smoothing or normalization, and spectral comparisons were restricted to descriptive examination of specified wavenumber windows. Local transmittance minima were tabulated without assigning chemical functional groups.

## Supporting information

Gut_mouth_superworm_MS_03Dec2026_1344-SI

## Acknowledgments

The authors thank Maksudur Rahman Nayem for his assistance with 16S rRNA gene sequencing, Affan Rafique for project administration and coordination, and Mohammad Moniruzzaman for technical assistance with ATR-FTIR characterizations.

## Use of generative AI tools

Generative AI tools, including ChatGPT and Codex (OpenAI) and Gemini (Google), were used to assist with computational workflow development, code generation and debugging, methodological exploration, and manuscript drafting and editing. Gemini and Codex were also used to generate, modify, and refine the illustrations in Figure 1. AI-assisted computational analyses were reviewed and validated through independent calculations and comparisons of analytical outputs with source data. The authors reviewed AI-assisted manuscript content and illustrations for scientific accuracy. Study design, scientific interpretation, final analytical decisions, and responsibility for the manuscript remained with the authors.

## Author contributions

**Ifthikhar Zaman:** Conceptualization, Data curation, Formal analysis, Funding acquisition, Investigation, Methodology, Resources, Validation, Writing – review & editing.

**Md. Anisuzzaman:** Funding acquisition, Investigation, Resources, Writing – review & editing.

**Iftekhar Bin Naser:** Funding acquisition, Investigation, Project administration, Resources, Writing – review & editing.

**M. Mahboob Hossain:** Conceptualization, Funding acquisition, Investigation, Methodology, Project administration, Resources, Supervision, Writing – review & editing.

**Mahdi Muhammad Moosa:** Conceptualization, Data curation, Formal analysis, Funding acquisition, Investigation, Methodology, Project administration, Resources, Supervision, Validation, Visualization, Writing – original draft, Writing – review & editing.

## Ethics statement

This study involved commercially obtained larvae of *Zophobas atratus*, an invertebrate insect species. No human participants or vertebrate animals were involved. Institutional ethical approval was not required for this study.

## Data availability

Raw Oxford Nanopore 16S rRNA gene amplicon sequencing reads from the host-associated and *ex vivo* experiments have been deposited in the European Nucleotide Archive (ENA) under study accession PRJEB131083. Sample metadata, genus-level relative-abundance profiles, paired-comparison metrics, and processed film-characterization data are provided in the Supporting Information (Tables S1–S8 and Figures S1–S4).

