## Supplementary material for "Superworm gut–mouthpart microbiomes and community differentiation in polyethylene enrichments": Gut_mouth_superworm_MS_03Dec2026_1344-SI

**Correspondence:**
mahdi.moosa@bracu.ac.bd  mmhossain@bracu.ac.bd


---

#### Contents



**Supplementary Figures**

Figure S1. LLDPE film surface morphology ..... S3
Figure S2. EDX elemental composition ..... S4
Figure S3. ATR-FTIR spectral profiles ..... S5
Figure S4. Host-associated and *ex vivo* microbiomes ..... S6

**Supplementary Tables**

Table S1. Sample identifiers and pairing structure ..... S7
Table S2. Host-associated genus abundances ..... S8
Table S3. Paired gut–mouthpart metrics ..... S9
Table S4. *Ex vivo* genus abundances ..... S10
Table S5. Paired *ex vivo* culture metrics ..... S10
Table S6. Matched-source-pool analyses ..... S11
Table S7. EDX atomic composition ..... S12
Table S8. ATR-FTIR spectral-window measurements ..... S13

### Film identifiers for Figures S1–S3

S01–S06 identify LLDPE films recovered from six secondary 14-day exposure treatments established using material from the original enrichment cultures. Each film was divided for ATR-FTIR and SEM–EDX analyses.

The sequenced enrichment cultures (1–3 and A–C) have separate identifiers, with S and P denoting their planktonic and LLDPE-associated endpoint fractions, respectively. The characterized films were distinct from the sequenced fractions and should not be treated as directly matched specimens.

| Film | Treatment |
| --- | --- |
| S01 | Direct mouthpart culture |
| S02 | Direct gut culture |
| S03 | Clarified mouthpart supernatant |
| S04 | Heat-treated clarified mouthpart supernatant |
| S05 | Clarified gut supernatant |
| S06 | Heat-treated clarified gut supernatant |

### Supplementary Figure S1

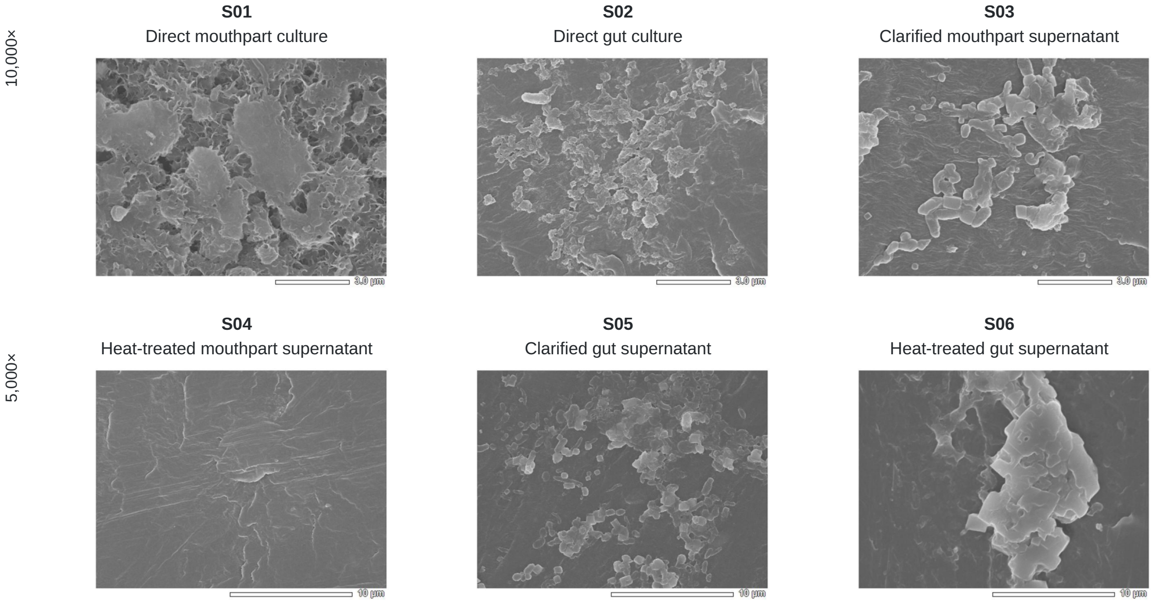



**Recovered LLDPE films exhibit heterogeneous surface features.** Scanning electron microscopy (SEM) images of six LLDPE films (S01–S06) recovered after secondary 14-day exposures derived from the enrichment cultures. One selected field is shown per film. S01–S03 were imaged at 10,000$\times$ with 3 $\mu$m scale bars, whereas S04–S06 were imaged at 5,000$\times$ with 10 $\mu$m scale bars. Original instrument scale bars are retained. The images provide qualitative observations of local surface morphology rather than quantitative comparisons of film-wide characteristics.

### Supplementary Figure S2

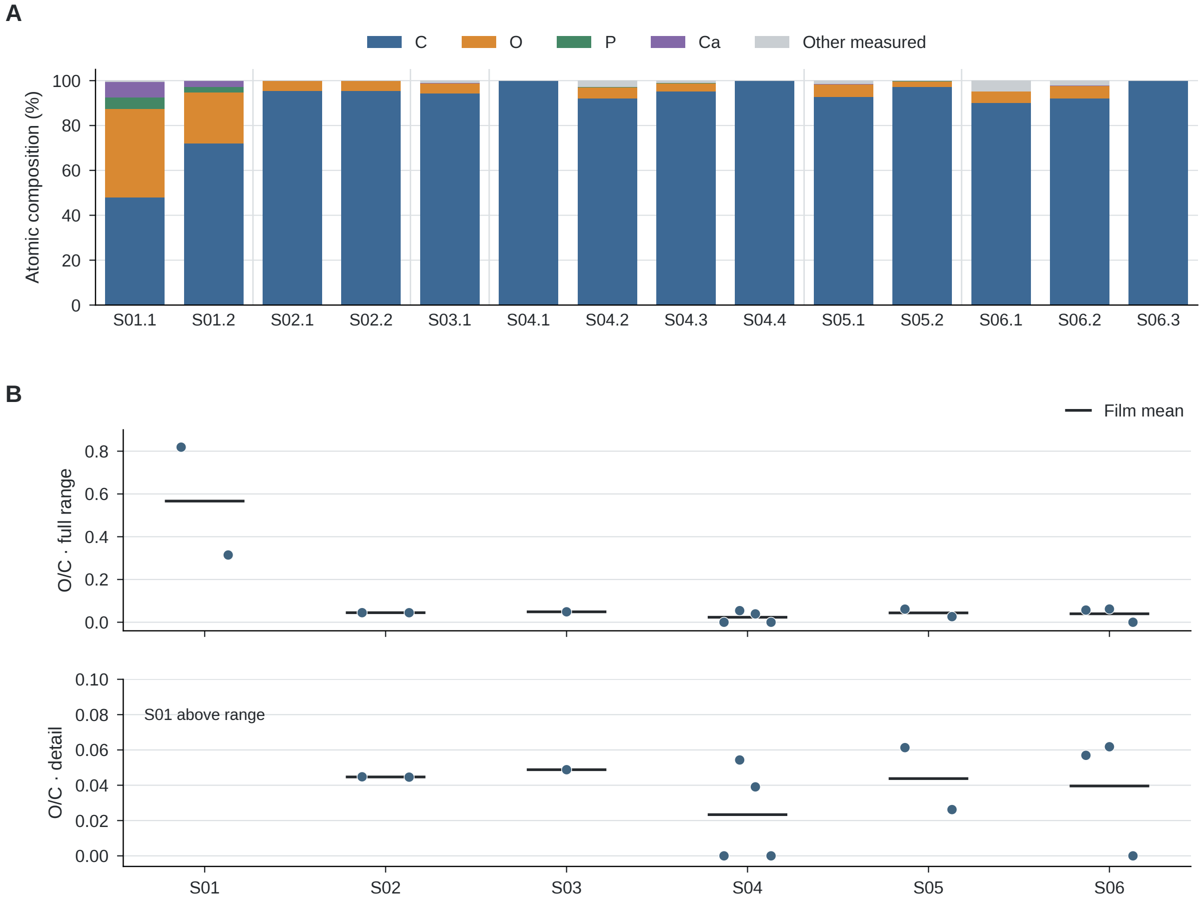



**EDX analysis reveals heterogeneous elemental composition across recovered LLDPE films.** Energy-dispersive X-ray spectroscopy (EDX) measurements at 14 technical spots across six LLDPE films (S01–S06). **A,** Atomic percentages of detected elements at individual spots, identified by film and spot number. The gray category includes measured elements other than carbon (C), oxygen (O), phosphorus (P), and calcium (Ca). **B,** Atomic oxygen-to-carbon ratios (O/C) at individual spots, displayed at full scale and in an enlarged low-range view. Horizontal ticks indicate arithmetic means of technical spots measured on each film. The enlarged view excludes the higher S01 values because of its restricted scale. One film was analyzed per condition, with multiple technical spots for some films. The measurements describe local elemental composition and do not independently establish polymer oxidation or degradation. Underlying spot-level elemental measurements are provided in Table S7.

### Supplementary Figure S3

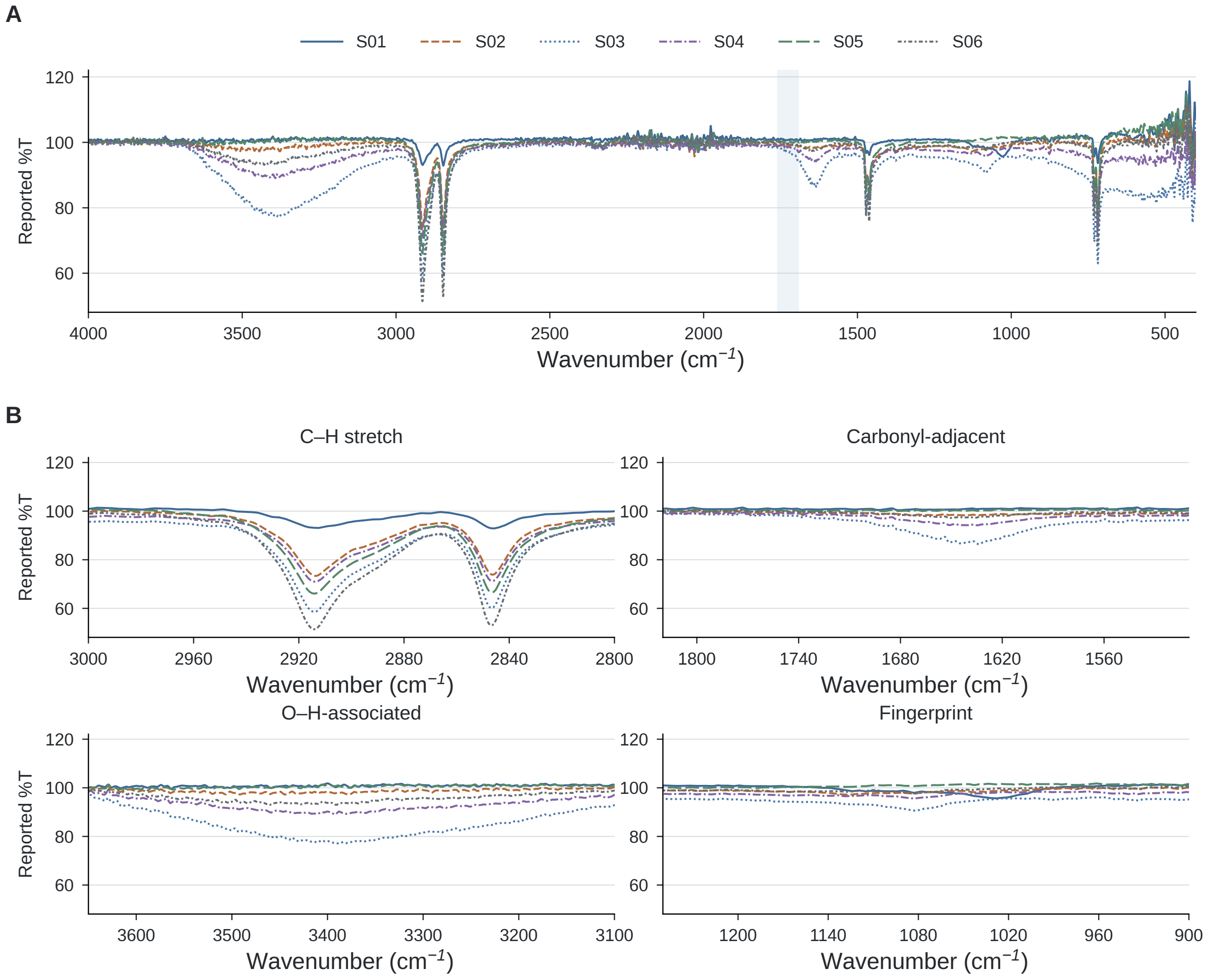



**Recovered LLDPE films exhibit variable ATR-FTIR transmittance profiles.** Attenuated total reflectance Fourier-transform infrared (ATR-FTIR) spectra of six LLDPE films (S01–S06) recovered after secondary 14-day exposures derived from the enrichment cultures. **A,** Instrument-reported transmittance across the full displayed wavenumber range, with shading highlighting the 1690–1760 $\mathrm{cm}^{-1}$ region. **B,** Enlarged spectral windows at 3000–2800, 1820–1510, 3650–3100, and 1250–900 $\mathrm{cm}^{-1}$. Wavenumber decreases from left to right in all panels, and colors and line styles identify the same films throughout. Transmittance values exceeding 100% are retained as reported by the instrument. The spectra provide descriptive comparisons of the recovered films but do not independently establish chemical modification or degradation of the polymer.

### Supplementary Figure S4

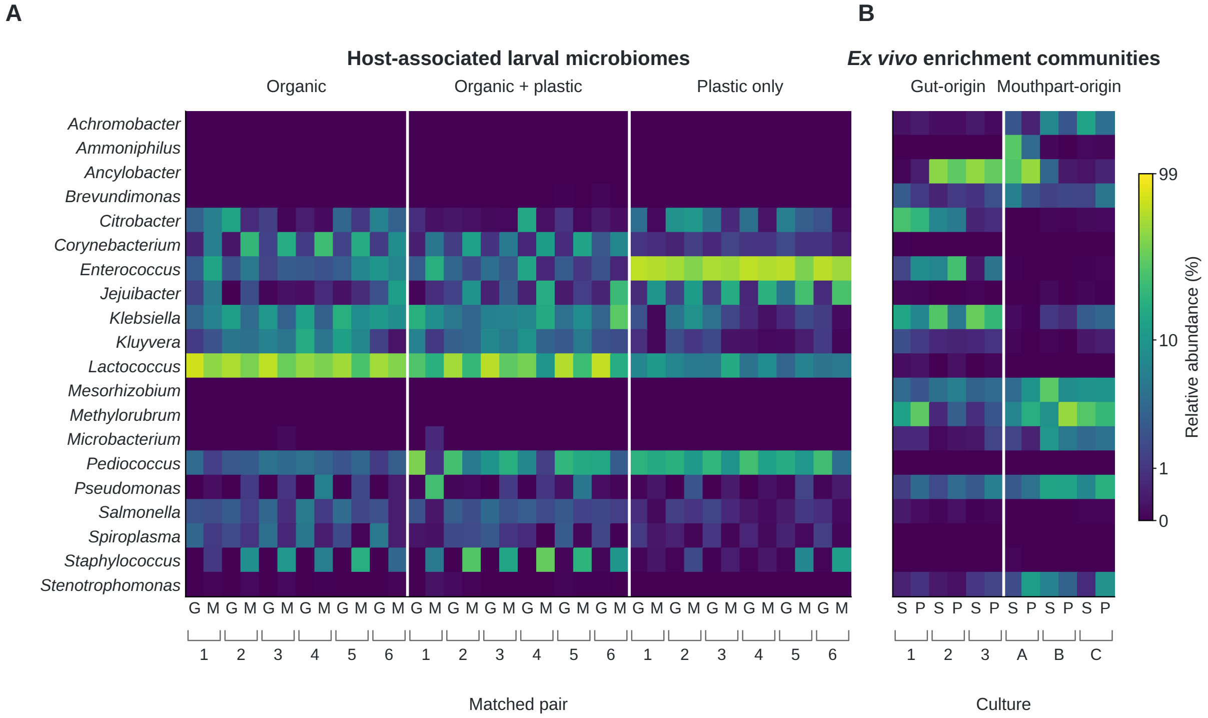



**Host-associated and *ex vivo* enrichment communities exhibit distinct genus-level profiles.** Genus-level relative abundances across two independent experimental systems, shown for 20 genera selected from the 12 most abundant genera in each system and eight prespecified genera. Both panels use the same color scale based on $\log_{10}(1 + \text{relative abundance [\%]})$, with colorbar labels expressed in original percentage units. Dark violet indicates zero recorded relative abundance, while gray indicates unavailable values. **A, Host-associated larval microbiomes.** Thirty-six profiles from organic, organic plus plastic, and plastic-only feeding conditions. Within each condition, six brackets identify matched gut (G) and mouthpart (M) profiles from pools of ten larvae. Each feeding condition was represented by one rearing container. **B, *Ex vivo* enrichment communities.** Twelve endpoint profiles from six separately maintained 37-day enrichment cultures originating from three matched pools of three larvae each. Gut-origin cultures 1–3 and mouthpart-origin cultures A–C were derived from the same larval pools (1/A, 2/B, and 3/C, respectively). Planktonic (S) and LLDPE-associated (P) fractions were sampled from each culture. Starting inoculum communities were not sequenced. Comparisons between the two experimental systems are descriptive and do not establish temporal succession or lineage continuity.

### Supplementary tables

The accompanying TSV files preserve the complete tables, their source column names and numerical precision. Selected columns and display rounding are used below. A dash indicates an inapplicable or unavailable entry.

#### Table S1. Sample identifiers, experimental conditions, and pairing structure

Each feeding condition had one independently maintained rearing container, with six matched gut–mouthpart pools. Gut and mouthpart material within a pool came from the same ten larvae. The host-associated experiment supplied 36 libraries and was independent of the *ex vivo* experiment. The six *ex vivo* cultures were maintained separately for 37 days. Each pair of anatomical inocula came from the same three larvae. Each culture yielded one planktonic (S) and one linear low-density polyethylene (LLDPE)-associated (P) endpoint. Br-* labels identify libraries. Barcode IDs in the TSV identify demultiplexed sequencing bins within each experiment. The TSV contains all 48 libraries.

`Table_S1_sample_metadata_48.tsv`

**A. Host-associated sampling**

| Feeding condition | Source pool | Gut library | Mouthpart library | Larvae |
| --- | --- | --- | --- | ---: |
| Organic | A-pool-1 | Br-1 | Br-7 | 10 |
| Organic | A-pool-2 | Br-2 | Br-8 | 10 |
| Organic | A-pool-3 | Br-3 | Br-9 | 10 |
| Organic | A-pool-4 | Br-4 | Br-10 | 10 |
| Organic | A-pool-5 | Br-5 | Br-11 | 10 |
| Organic | A-pool-6 | Br-6 | Br-12 | 10 |
| Organic + plastic | B-pool-1 | Br-13 | Br-19 | 10 |
| Organic + plastic | B-pool-2 | Br-14 | Br-20 | 10 |
| Organic + plastic | B-pool-3 | Br-15 | Br-21 | 10 |
| Organic + plastic | B-pool-4 | Br-16 | Br-22 | 10 |
| Organic + plastic | B-pool-5 | Br-17 | Br-23 | 10 |
| Organic + plastic | B-pool-6 | Br-18 | Br-24 | 10 |
| Plastic only | C-pool-1 | Br-25 | Br-31 | 10 |
| Plastic only | C-pool-2 | Br-26 | Br-32 | 10 |
| Plastic only | C-pool-3 | Br-27 | Br-33 | 10 |
| Plastic only | C-pool-4 | Br-28 | Br-34 | 10 |
| Plastic only | C-pool-5 | Br-29 | Br-35 | 10 |
| Plastic only | C-pool-6 | Br-30 | Br-36 | 10 |

**B. *Ex vivo* enrichment**

| Larval source pool | Gut S | Gut P | Mouthpart S | Mouthpart P | Larvae |
| --- | --- | --- | --- | --- | ---: |
| Pool 1 | 1S | 1P | AS | AP | 3 |
| Pool 2 | 2S | 2P | BS | BP | 3 |
| Pool 3 | 3S | 3P | CS | CP | 3 |

### Table S2. Genus-level relative abundances in host-associated larval microbiomes

Selected genera are shown as percentages of each library. See Table S1 for feeding conditions, anatomical sites and matched pools. The TSV retains all 36 profiles and 105 genus columns as unit-sum fractions.

`Table_S2_host_genus_abundances.tsv`

| Library | *Lactococcus* | *Enterococcus* | *Pediococcus* | *Klebsiella* | *Jejuibacter* |
| --- | ---: | ---: | ---: | ---: | ---: |
| Br-1 | 70.53 | 2.77 | 3.82 | 3.33 | 1.44 |
| Br-2 | 56.23 | 2.01 | 2.46 | 12.26 | 0.00 |
| Br-3 | 62.49 | 1.51 | 4.72 | 10.43 | 0.07 |
| Br-4 | 46.29 | 2.57 | 4.43 | 12.69 | 0.19 |
| Br-5 | 50.99 | 2.85 | 2.37 | 17.32 | 0.22 |
| Br-6 | 51.95 | 10.33 | 1.20 | 10.92 | 2.07 |
| Br-7 | 45.05 | 13.83 | 1.32 | 6.64 | 5.85 |
| Br-8 | 38.52 | 5.28 | 2.61 | 3.98 | 1.93 |
| Br-9 | 34.03 | 2.68 | 3.71 | 3.08 | 0.23 |
| Br-10 | 39.12 | 2.14 | 3.31 | 3.01 | 0.74 |
| Br-11 | 25.53 | 7.32 | 3.42 | 8.04 | 0.75 |
| Br-12 | 41.07 | 7.16 | 2.92 | 8.36 | 11.73 |
| Br-13 | 27.23 | 2.68 | 39.27 | 17.31 | 0.07 |
| Br-14 | 51.41 | 3.57 | 24.21 | 5.19 | 1.49 |
| Br-15 | 59.99 | 4.19 | 9.77 | 6.40 | 0.56 |
| Br-16 | 37.47 | 13.86 | 7.46 | 7.65 | 0.51 |
| Br-17 | 58.05 | 2.69 | 19.49 | 4.44 | 0.39 |
| Br-18 | 65.03 | 2.26 | 14.57 | 3.30 | 0.60 |
| Br-19 | 17.62 | 17.17 | 0.93 | 8.70 | 0.81 |
| Br-20 | 20.63 | 1.71 | 5.41 | 3.41 | 9.25 |
| Br-21 | 30.84 | 2.49 | 17.42 | 6.72 | 2.94 |
| Br-22 | 10.24 | 0.62 | 1.35 | 15.32 | 16.39 |
| Br-23 | 22.63 | 1.08 | 15.00 | 8.05 | 1.30 |
| Br-24 | 16.36 | 0.62 | 2.78 | 29.91 | 21.58 |
| Br-25 | 7.23 | 61.71 | 18.36 | 2.13 | 0.76 |
| Br-26 | 7.12 | 53.12 | 17.67 | 4.87 | 1.46 |
| Br-27 | 5.28 | 55.03 | 19.42 | 4.44 | 1.34 |
| Br-28 | 4.74 | 61.96 | 23.98 | 0.67 | 0.62 |
| Br-29 | 3.32 | 60.50 | 15.99 | 0.70 | 4.90 |
| Br-30 | 4.77 | 61.57 | 23.30 | 1.25 | 0.73 |
| Br-31 | 11.14 | 57.85 | 15.26 | 0.08 | 10.20 |
| Br-32 | 5.42 | 41.13 | 10.97 | 9.09 | 11.58 |
| Br-33 | 15.36 | 51.09 | 9.44 | 1.58 | 16.08 |
| Br-34 | 8.04 | 56.73 | 12.72 | 0.24 | 17.95 |
| Br-35 | 6.73 | 39.03 | 10.38 | 1.75 | 24.29 |
| Br-36 | 5.23 | 49.78 | 4.11 | 0.14 | 25.80 |

### Table S3. Paired gut–mouthpart diversity, dissimilarity, and compositional similarity

Original Bray–Curtis dissimilarity uses all genera. The exclusion removes *Lactococcus*, *Enterococcus*, and *Pediococcus* and renormalizes the remaining abundances within each profile. Effective Shannon diversity is the effective number of genera ($\exp H'$). Renkonen similarity is the sum of genus-wise relative-abundance minima for the matched gut and mouthpart profiles. Each three-genus percentage uses that pair’s Renkonen similarity as its denominator. Feeding-condition summaries in Fig. 3C are unweighted arithmetic means of within-pair percentages. Ratios formed from condition-level mean contributions use a different aggregation.

`Table_S3_paired_anatomical_metrics.tsv`

| Library pair | Bray–Curtis original | Bray–Curtis after exclusion | Effective diversity, gut | Effective diversity, mouthpart | Renkonen similarity (%) | Three-genus share (%) |
| --- | ---: | ---: | ---: | ---: | ---: | ---: |
| Br-1/Br-7 | 0.342 | 0.379 | 4.039 | 7.965 | 65.8 | 74.7 |
| Br-2/Br-8 | 0.428 | 0.726 | 4.794 | 8.731 | 57.2 | 75.2 |
| Br-3/Br-9 | 0.474 | 0.743 | 4.478 | 9.170 | 52.6 | 74.6 |
| Br-4/Br-10 | 0.415 | 0.742 | 6.283 | 7.772 | 58.5 | 76.2 |
| Br-5/Br-11 | 0.472 | 0.630 | 5.377 | 10.506 | 52.8 | 58.2 |
| Br-6/Br-12 | 0.317 | 0.575 | 6.390 | 8.242 | 68.3 | 72.4 |
| Br-13/Br-19 | 0.656 | 0.774 | 5.270 | 12.069 | 34.4 | 61.7 |
| Br-14/Br-20 | 0.562 | 0.636 | 5.236 | 9.728 | 43.8 | 63.3 |
| Br-15/Br-21 | 0.376 | 0.544 | 4.868 | 9.516 | 62.4 | 69.1 |
| Br-16/Br-22 | 0.723 | 0.715 | 7.421 | 7.895 | 27.7 | 44.1 |
| Br-17/Br-23 | 0.496 | 0.633 | 4.766 | 9.692 | 50.4 | 76.8 |
| Br-18/Br-24 | 0.683 | 0.606 | 4.322 | 7.836 | 31.7 | 62.3 |
| Br-25/Br-31 | 0.161 | 0.744 | 3.838 | 3.932 | 83.9 | 95.7 |
| Br-26/Br-32 | 0.224 | 0.339 | 4.874 | 7.301 | 77.6 | 74.1 |
| Br-27/Br-33 | 0.272 | 0.685 | 5.050 | 4.674 | 72.8 | 90.4 |
| Br-28/Br-34 | 0.221 | 0.760 | 3.287 | 3.821 | 77.9 | 95.3 |
| Br-29/Br-35 | 0.352 | 0.544 | 4.379 | 6.477 | 64.8 | 81.4 |
| Br-30/Br-36 | 0.382 | 0.855 | 3.571 | 4.136 | 61.8 | 94.9 |

#### Table S4. Genus-level relative abundances in *ex vivo* enrichment communities

Selected genera are shown as percentages. S denotes the planktonic fraction and P denotes the LLDPE-associated fraction. See Table S1 for the within-culture S/P pairing and shared larval sources across origins. The TSV retains all 12 endpoint profiles and all genus columns as unit-sum fractions.

`Table_S4_ex_vivo_genus_abundances.tsv`

| Library | *Ancylobacter* | *Methylorubrum* | *Klebsiella* | *Mesorhizobium* | *Pseudomonas* | *Enterococcus* |
|---|---:|---:|---:|---:|---:|---:|
| 1P | 0.42 | 31.06 | 7.28 | 2.39 | 3.77 | 8.29 |
| 2P | 31.08 | 2.98 | 5.27 | 6.11 | 3.86 | 24.21 |
| 3P | 31.89 | 2.43 | 20.10 | 3.93 | 6.34 | 4.81 |
| AP | 46.96 | 16.95 | 0.03 | 9.92 | 4.43 | 0.00 |
| BP | 0.36 | 47.56 | 0.77 | 8.59 | 13.47 | 0.01 |
| CP | 0.58 | 20.49 | 3.61 | 9.78 | 17.24 | 0.05 |
| 1S | 0.07 | 12.68 | 14.19 | 3.85 | 1.25 | 1.54 |
| 2S | 43.97 | 0.66 | 27.39 | 4.34 | 1.81 | 7.10 |
| 3S | 46.49 | 0.84 | 33.07 | 3.20 | 2.56 | 0.32 |
| AS | 27.17 | 7.09 | 0.15 | 3.89 | 2.54 | 0.03 |
| BS | 3.57 | 9.10 | 1.11 | 29.88 | 13.77 | 0.00 |
| CS | 0.27 | 28.24 | 2.76 | 9.33 | 7.38 | 0.03 |

#### Table S5. Within-culture compositional dissimilarity and diversity of planktonic and LLDPE-associated communities

Rows compare paired planktonic (S) and LLDPE-associated (P) endpoints within a culture. Normalized Hellinger distance is the Euclidean distance between square-root-transformed profiles divided by $\sqrt{2}$. Effective Shannon diversity is the effective number of genera ($\exp H'$). The difference is the value for P minus the value for S. See Table S1 for matching across cultures.

`Table_S5_paired_culture_metrics.tsv`

| S/P pair | Bray–Curtis dissimilarity | Normalized Hellinger distance | Effective Shannon diversity, S | Effective Shannon diversity, P | Effective Shannon difference, P minus S |
|---|---:|---:|---:|---:|---:|
| 1S/1P | 0.365 | 0.311 | 13.696 | 11.635 | -2.061 |
| 2S/2P | 0.378 | 0.345 | 5.722 | 10.104 | 4.382 |
| 3S/3P | 0.290 | 0.253 | 4.770 | 8.732 | 3.962 |
| AS/AP | 0.482 | 0.416 | 9.302 | 5.573 | -3.729 |
| BS/BP | 0.468 | 0.405 | 11.500 | 7.758 | -3.742 |
| CS/CP | 0.315 | 0.303 | 13.128 | 15.264 | 2.135 |

### Table S6. Matched-source-pool analyses of planktonic and LLDPE-associated community differences

S and P denote the planktonic and linear low-density polyethylene (LLDPE)-associated fractions sampled at each culture endpoint. Separately maintained gut and mouthpart cultures were matched by larval source (1/A, 2/B, 3/C), with three larvae per pool and six paired S/P contrasts in total. Each contrast $D$ is the P-minus-S difference of Hellinger-transformed (square-root) genus relative abundances closed to unit sum. Pool vectors average the two culture contrasts within a pool. Pooled and origin statistics are the Euclidean norms of the mean pool vector and the mean within-pool gut-minus-mouthpart contrast, respectively, divided by $\sqrt{2}$. Gut and mouthpart columns give descriptive norms of their respective mean $D$ vectors with the same scaling. Each test enumerates all eight sign configurations, using joint signs for S/P or an origin swap within each pool. The minimum exact $p$ is 0.25. Excluded genera were removed from each profile before renormalization to unit sum. Dominant 3 comprises *Methylorubrum*, *Ancylobacter*, and *Enterococcus*. Dominant 4 also includes *Klebsiella*. Retained abundance is summarized before renormalization. Baseline between-pool cosines ranged from 0.285 to 0.377. Part B reports the cosine between retained pool vectors and the cosine of their mean with the full pooled vector. Exclusions and complete-pool omissions assess descriptive robustness. The exact results are exploratory.

`Table_S6_matched_pool_sensitivity_analyses.tsv`

**A. Baseline and genus exclusions**

| Scenario | Pools | Exact assignments | Pooled statistic | $p$ | Origin statistic | $p$ | Gut shift | Mouthpart shift | Retained % mean/min |
| --- | ---: | ---: | ---: | ---: | ---: | ---: | ---: | ---: | ---: |
| Baseline | 3 | 8 | 0.202 | 0.25 | 0.288 | 0.25 | 0.248 | 0.248 | 100.0/100.0 |
| Exclude *Methylorubrum* | 3 | 8 | 0.193 | 0.25 | 0.304 | 0.25 | 0.243 | 0.248 | 85.0/52.4 |
| Exclude *Ancylobacter* | 3 | 8 | 0.230 | 0.25 | 0.328 | 0.25 | 0.290 | 0.275 | 80.6/53.0 |
| Exclude *Enterococcus* | 3 | 8 | 0.195 | 0.25 | 0.256 | 0.50 | 0.218 | 0.248 | 96.1/75.8 |
| Exclude *Klebsiella* | 3 | 8 | 0.197 | 0.25 | 0.272 | 0.25 | 0.228 | 0.249 | 90.4/66.9 |
| Exclude dominant 3 | 3 | 8 | 0.215 | 0.25 | 0.309 | 0.25 | 0.250 | 0.278 | 61.7/36.1 |
| Exclude dominant 4 | 3 | 8 | 0.198 | 0.25 | 0.285 | 0.25 | 0.201 | 0.281 | 52.1/19.3 |
| Exclude unclassified | 3 | 8 | 0.202 | 0.25 | 0.288 | 0.25 | 0.248 | 0.248 | 100.0/100.0 |

**B. Complete-pool omission (descriptive)**

| Omitted pool | Pools retained | Pooled statistic | Cosine between remaining pools | Cosine to full pooled vector |
| --- | ---: | ---: | ---: | ---: |
| Pool 1 (1/A) | 2 | 0.205 | 0.285 | 0.895 |
| Pool 2 (2/B) | 2 | 0.212 | 0.328 | 0.898 |
| Pool 3 (3/C) | 2 | 0.246 | 0.377 | 0.944 |

### Table S7. EDX elemental composition at individual technical spots on recovered LLDPE films

Energy-dispersive X-ray spectroscopy (EDX) values are atomic percentages. O/C is the ratio of oxygen to carbon atomic percentages at each spot. One film was available per condition. Multiple spots on a film are technical measurements within that film. Spot locations are unverified. The measurements are descriptive.

`Table_S7_EDX_atomic_pct_14_spots.tsv`

| Film-spot | C | O | Na | Mg | P | Ca | Cl | K | S | Cu | O/C |
| --- | ---: | ---: | ---: | ---: | ---: | ---: | ---: | ---: | ---: | ---: | ---: |
| S01-1 | 48.02 | 39.32 | 0.37 | 0.28 | 5.26 | 6.76 | 0.00 | 0.00 | 0.00 | 0.00 | 0.819 |
| S01-2 | 72.08 | 22.67 | 0.00 | 0.00 | 2.41 | 2.84 | 0.00 | 0.00 | 0.00 | 0.00 | 0.315 |
| S02-1 | 95.57 | 4.28 | 0.00 | 0.00 | 0.00 | 0.15 | 0.00 | 0.00 | 0.00 | 0.00 | 0.045 |
| S02-2 | 95.53 | 4.26 | 0.00 | 0.00 | 0.13 | 0.07 | 0.00 | 0.00 | 0.00 | 0.00 | 0.045 |
| S03-1 | 94.26 | 4.60 | 0.54 | 0.00 | 0.00 | 0.09 | 0.39 | 0.11 | 0.00 | 0.00 | 0.049 |
| S04-1 | 100.00 | 0.00 | 0.00 | 0.00 | 0.00 | 0.00 | 0.00 | 0.00 | 0.00 | 0.00 | 0.000 |
| S04-2 | 92.07 | 5.00 | 1.44 | 0.00 | 0.00 | 0.19 | 1.12 | 0.18 | 0.00 | 0.00 | 0.054 |
| S04-3 | 95.20 | 3.72 | 0.53 | 0.00 | 0.00 | 0.13 | 0.42 | 0.00 | 0.00 | 0.00 | 0.039 |
| S04-4 | 100.00 | 0.00 | 0.00 | 0.00 | 0.00 | 0.00 | 0.00 | 0.00 | 0.00 | 0.00 | 0.000 |
| S05-1 | 92.80 | 5.69 | 0.67 | 0.00 | 0.00 | 0.00 | 0.53 | 0.18 | 0.13 | 0.00 | 0.061 |
| S05-2 | 97.27 | 2.55 | 0.00 | 0.00 | 0.00 | 0.08 | 0.09 | 0.00 | 0.00 | 0.00 | 0.026 |
| S06-1 | 90.09 | 5.13 | 1.91 | 0.00 | 0.00 | 0.07 | 1.99 | 0.53 | 0.00 | 0.30 | 0.057 |
| S06-2 | 92.06 | 5.69 | 0.79 | 0.00 | 0.00 | 0.11 | 0.83 | 0.20 | 0.00 | 0.31 | 0.062 |
| S06-3 | 100.00 | 0.00 | 0.00 | 0.00 | 0.00 | 0.00 | 0.00 | 0.00 | 0.00 | 0.00 | 0.000 |

### Table S8. ATR-FTIR transmittance minima within predefined spectral inspection windows

Each row gives the wavenumber and instrument-reported transmittance at the minimum of one predefined inspection window. These windows differ from the display windows in Fig. S3. The minima are descriptive and chemical peak assignments remain unconfirmed. The source TSV preserves the recorded values, including transmittance above 100%. Original background and reference acquisition records remain unresolved.

`Table_S8_ATR_FTIR_spectral_windows.tsv`

| Film | Inspection window ($\mathrm{cm}^{-1}$) | Minimum wavenumber ($\mathrm{cm}^{-1}$) | Minimum transmittance (%) |
| --- | --- | ---: | ---: |
| S01 | 2800–3000 | 2845.94 | 92.891 |
| S01 | 1700–1760 | 1737.55 | 100.576 |
| S01 | 1600–1680 | 1679.69 | 100.407 |
| S01 | 3200–3600 | 3563.32 | 99.564 |
| S01 | 1000–1150 | 1029.80 | 95.666 |
| S02 | 2800–3000 | 2913.43 | 73.356 |
| S02 | 1700–1760 | 1738.51 | 98.850 |
| S02 | 1600–1680 | 1673.43 | 98.188 |
| S02 | 3200–3600 | 3444.24 | 97.221 |
| S02 | 1000–1150 | 1127.67 | 97.160 |
| S03 | 2800–3000 | 2913.91 | 58.600 |
| S03 | 1700–1760 | 1703.80 | 95.878 |
| S03 | 1600–1680 | 1633.89 | 86.393 |
| S03 | 3200–3600 | 3389.28 | 77.088 |
| S03 | 1000–1150 | 1082.35 | 90.594 |
| S04 | 2800–3000 | 2913.91 | 70.960 |
| S04 | 1700–1760 | 1708.14 | 97.990 |
| S04 | 1600–1680 | 1634.38 | 94.157 |
| S04 | 3200–3600 | 3392.17 | 89.025 |
| S04 | 1000–1150 | 1082.83 | 95.615 |
| S05 | 2800–3000 | 2913.91 | 66.057 |
| S05 | 1700–1760 | 1738.51 | 99.801 |
| S05 | 1600–1680 | 1673.91 | 99.863 |
| S05 | 3200–3600 | 3587.43 | 98.868 |
| S05 | 1000–1150 | 1126.71 | 100.290 |
| S06 | 2800–3000 | 2914.40 | 51.427 |
| S06 | 1700–1760 | 1700.43 | 98.955 |
| S06 | 1600–1680 | 1650.77 | 97.182 |
| S06 | 3200–3600 | 3460.63 | 92.911 |
| S06 | 1000–1150 | 1082.35 | 97.646 |
